# Ancient transposable element insertions supplied homeobox transcription factor binding sites for telencephalon development

**DOI:** 10.64898/2026.12.02.770879

**Authors:** Katherine M Bonefas, Sophia Gerrans, Eirene Markenscoff-Papadimitriou

## Abstract

The emergence of the six-layered neocortex in mammals and its subsequent elaboration in humans is considered the foundation of our advanced cognitive capacity. Phenotypic and molecular characterization of the vertebrate telencephalon indicates the neocortical layers emerged through the diversification of ancestral transcriptional programs present within stem amniotes. Despite extensive knowledge about the transcription factors that specify cortical neuron lineages, the molecular mechanisms underlying these changes remain unclear. Approximately half of vertebrate genomes are derived from transposable elements (TEs), selfish DNA sequences that can populate novel genomic loci and thereby accelerate evolutionary innovations. We found predicted *cis*-regulatory elements active within the developing human telencephalon (cortex and ganglionic eminences) are enriched for 17 ancient TE subfamilies that first emerged within tetrapods, amniotes, mammals, and dry-nosed primates. These TE-provided sequences are enriched for homeobox transcription factor binding motifs, a deeply conserved transcription factor family crucial for specifying telencephalic neuronal lineages. Using transcription factor footprinting, we demonstrate 6 TE subfamilies — LFSINE_Vert, AmnSINE1, UCON105, X2a_DNA, MamRep434, and MER124 — recruit homeobox transcription factors within the developing human telencephalon and are bound by homeobox transcription factors in the developing mouse ganglionic eminences by ChIP-seq. CUT&RUN and ChIPexo for LHX2, a central regulator of corticogenesis, revealed direct homeobox recruitment to TE-provided motifs at near base-pair resolution in the developing mouse cortex. TE-provided homeobox binding sites show elevated sequence conservation and are predicted to regulate genes governing neurogenesis within developing excitatory and inhibitory cortical neurons. Finally, we demonstrate two highly conserved MamRep434 loci, act as enhancers within the ganglionic eminences *in vivo*. Altogether, our results suggest waves of TE insertions across the human evolutionary lineage introduced novel homeobox transcription factor binding sites, birthing new *cis*-regulatory elements within the developing telencephalon.

## INTRODUCTION

Human cognition emerged from the elaboration of the six-layered neocortex, the outermost portion of the cerebrum that integrates internal and external cues to carry out complex cognitive tasks like decision-making, sensory integration, spatial reasoning, and memory processing. The neocortex first emerged within the common ancestor of mammals, and this enhanced capacity to process sensory stimuli made mammals highly successful across diverse ecological niches^1,2^. In humans and other primates, the neocortex dramatically expanded and is thought to underlie unique human traits like complex language, abstract reasoning, and intelligence^3^. While the evolutionary origins of the neocortex remain unclear, comparative studies have identified alterations in conserved pathways to support neocortical innovations, such as increased rates of neuron production and enhanced dendritic complexity^4–8,2,9^. There is currently a concerted effort to characterize the genetic origins of these cortical innovations to illuminate the etiology of complex, human-specific cognitive disabilities, like autism spectrum disorder (ASD), bipolar, and schizophenria^10–13^.

The neocortex arises from the telencephalon, the anteriormost region of the embryonic forebrain, which comprises the dorsal pallium and the ventral subpallium: excitatory neurons are born in the dorsal pallium, while inhibitory neurons migrate tangentially into the pallium from the subpallial ganglionic eminences^14,15^. This process is orchestrated by transcription factors that activate gene regulatory networks in a spatiotemporal-dependent manner, enabling the birth and maturation of diverse excitatory and inhibitory cell types from shared progenitor pools^15^. Although the neocortex is unique to mammals, many diverse vertebrate species follow similar patterns of excitatory and inhibitory neuron production within the pallium and subpallium^16–19^, using orthologous transcription factors^17,19–22^. This suggests the emergence and subsequent elaboration of the neocortical layers arose through alterations of ancestral gene regulatory programs. Distal cis-regulatoy elements, such as enhancers, can act as potent drivers for evolutionary innovations by altering the timing, location, and degree of developmental gene expression^23,24^. Recent advances in genome sequencing have pinpointed changes within the non-coding genome as mediators of neocortical innovations^25–30^ and *de novo* mutations within enhancers are associated with neurodevelopmental and psychiatric disorders^10,31,32^. However, enhancers can be particularly challenging to identify as they are often highly specific to a particular cellular context and can act on genes thousands of base pairs away.

Approximately half of vertebrate genomes are derived from transposable elements (TEs), parasitic DNA sequences that can spread to novel genomic loci^33^. TEs use a variety of strategies to copy their sequences into novel locations, co-opting the host organism’s transcriptional machinery to express their own proteins for mobilization^33^. While TE insertions often cause detrimental effects to the host organism, they can also spark evolutionary innovation by scattering novel transcription factor binding sites throughout the genome, thereby rapidly altering preexisting transcription factor regulatory networks^34–36^. It is currently estimated that about 25% of human cis-regulatory elements across cell types are TE-derived, the majority of which provide lineage-specific transcription factor binding sites when compared to mice^35^. While best characterized in early embryogenesis, TE subfamilies can become preferentially co-opted for tissue and cell type-specific gene expression by harboring motifs for transcription factors specific to these niches^34,37^. Two TE subfamilies, AmnSINE1 and MER130, have been shown to act as enhancers within the developing mouse neocortex^38,39^ and others have been implicated in human fetal brain tissue^37^. However, the role of TEs in the development of human telencephalic tissues has yet to be explored.

In the present study, we interrogated the contribution of TEs to human telencephalon development by by analyzing ATAC-seq data (Assay for Transposase-Accessible Chromatin using sequencing) generated from 9 regions of the human fetal pallium (prefrontal cortex, somatosensory cortex, motor cortex, parietal lobe, and temporal lobe) and subpallium (caudal, medial, and lateral ganglionic eminences)^31^. We found predicted cis-Regulatory Elements (pREs) active within developing telencephalon are enriched for 17 ancient TE subfamilies (∼400-55 million years old). Intriguingly, 10 of the 17 enriched TE families harbor binding motifs for homeobox transcription factors, a deeply conserved transcription factor family essential for neuronal identity across animals and potent regulators of corticogenesis in mammals^40–43^. We show these highly conserved TE insertions recruit homeobox transcription factors within developing human and mouse cortex and ganglionic eminences. We then deeply characterized the binding profile of LHX2, a central regulator of corticogenesis, by CUT&RUN and ChIP-exo within the developing mouse cortex and demonstrated its recruitment to TE-provided motifs with near base-pair resolution. These highly conserved, TE-provided binding sites fall within or near genes involved in neurogenesis and differentiation, such as intellectual disability gene *PAK3*, the sonic hedgehog receptor *PTCH1*, and the neuronal proliferation and axon guidance regulator *ROBO1*. Finally, we highlight a therian mammal TE, MamRep434, that provided homeobox motifs and acts as an enhancer within developing inhibitory neuron populations. Our work identifies transposable elements as a source of conserved homeobox transcription factor binding sites used by both excitatory and inhibitory neuron lineages of the developing telencephalon, including loci that act as enhancers *in vivo*.

## RESULTS

### Ancient TE subfamilies are enriched at cis-regulatory elements within the developing human telencephalon

To elucidate how TE insertions influenced telencephalic cis-regulatory elements, we first analyzed the sequences of predicted distal Regulatory Elements (pREs) previously identified within the human fetal cortex and ganglionic eminences (Fig. 1A)^31^. Briefly, distal open chromatin regions (OCRs) identified across 9 regions of the developing human telencephalon were classified pREs by a machine learning algorithm trained on validated neuronal VISTA enhancers^31^. Of the 19,147 pREs identified within the developing human pallium and subpallium, we found 6,750 pREs (35.25%) substantially overlapped TEs annotated by RepeatMasker (Fig. 1A, see Methods). TEs that intersected with pREs spanned all TE classes, with DNA and LTR elements enriched (Fisher’s Exact test p = 5.107e-130, Odds Ratio = 1.967; p = 4.504e-41, Odds Ratio = 1.435, respectively) and SINE elements depleted (Fisher’s Exact test p = 1.023e-192, Odds Ratio = 0.487) when compared to their genome-wide frequency. Both pREs that contain TEs (TE-pREs) and those that do not (nonTE-pRE) are enriched for transcriptionally active or poised histone modifications (histone 3 lysine 27 acetylation, histone 3 lysine 4 monomethylation) and depleted for heterochromatic histone 3 lysine 9 trimethylation previously characterized within the developing human fetal prefrontal cortex^31^, supporting their regulatory potential (Fig. 1B).

**Figure 1.**
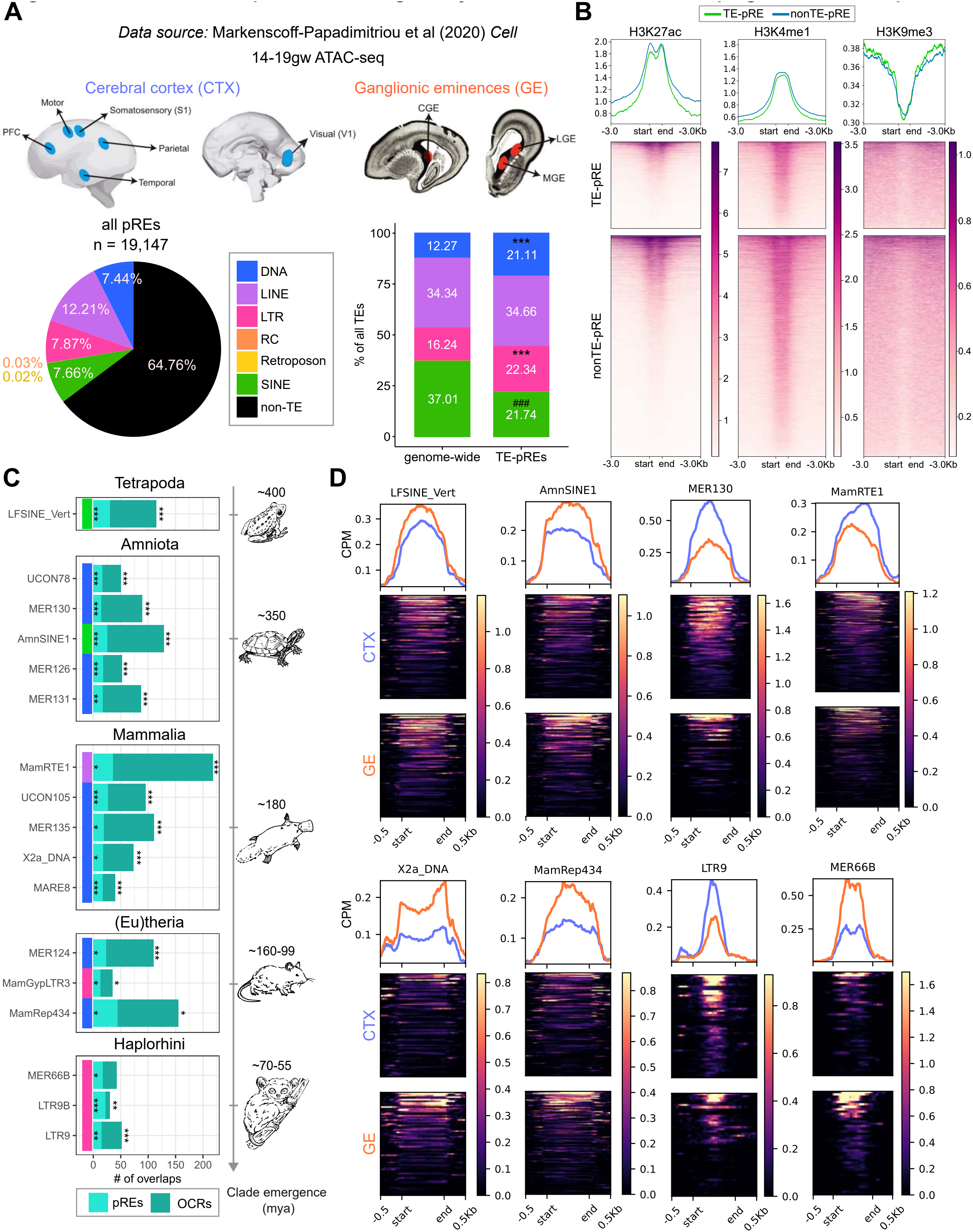
TEs are enriched at predicted cis-regulatory elements within the developing human telencephalon. **A.** Top - Overview of predicted regulatory elements (pREs) identified in Markenscoff-Papadimitriou et al (2020). ATAC-seq was performed on donor tissue ranging 14-19 gestational weeks of age (gw) across 9 regions of the developing telencephalon, including cortical tissues (CTX - the prefrontal cortex (PFC), motor cortex, somatosensory cortex, parietal cortex, temporal cortex) and the ganglionic eminences (GE - caudal ganglionic eminence (CGE), lateral ganglionic eminence (LGE), medial ganglionic eminence (MGE). Bottom, left - Percentage of pREs (n = 19,147) that overlap with transposable elements (TEs), based on hg38 RepeatMasker annotations and split by TE class. Bottom, right - Enrichment of different TE classes within pREs compared to their genome-wide distribution. DNA and LTR elements are over-represented (Fisher’s exact test, *** p≤0.001) while SINE elements are under-represented (Fisher’s exact test, ### p≤0.001). **B.** Accumulation of histone marks within the developing human prefrontal cortex at pREs with TEs (TE-pRE) compared to those without TEs (nonTE-pRE). Each row represents a pRE locus (start and end), comparing histone marks associated with active enhancers (H3K27ac, H3K4me1) and repressed chromatin regions (H3K9me3). Raw data from Markenscoff-Papadimitriou et al (2020). **C.** TE subfamilies enriched within pREs and open chromatin regions (OCRs) (permutation p-value ≤ 0.05, 1,000 permutations, ≥ 12 loci overlapping pREs, * p≤0.05, ** p≤0.01, *** p≤0.001). TEs are sorted by the average percent Kimura divergence from consensus sequence (RepeatMasker) and split by oldest evolutionary clade in which they are present (Dfam), with the approximate age of the clade emergence in millions of years ago (mya). Color represents the class of the element (blue = DNA, purple = LINE, pink = LTR, green = SINE). **D.** Average chromatin accessibility across enriched TE subfamilies within OCRs (blue = cortex, orange = ganglionic eminences). Start and end correspond to the beginning and end of the element. Solid lines represent average ATAC-seq signals of merged files, normalized to sequencing depth (counts per million mapped reads, CPM).

Within a given TE class, different TE subfamilies are composed of unique DNA sequences that emerged within distinct evolutionary lineages^33^. We found 17 TE subfamilies are overrepresented within pREs when compared to chance (Fig. 1C, permutation p-value ≤0.05, 1,000 shuffles, ≥12 overlaps). These TE subfamilies are found across many modern animal species and are predicted to have first emerged within the common ancestors of tetrapods, amniotes (terrestrial egg-laying animals), mammals, placental mammals, and haplorhines (dry-nosed primates)^44^, indicating they were once active approximately 400-55 million years ago^45–50^. These families include two TEs that have been previously identified as enhancers within the embryonic mouse cortex (MER130 and AmnSINE1)^38,39^, while the remaining subfamilies have yet to be described in neocortical development. 16 of the 17 TE subfamilies were also significantly over-represented across all distal OCRs, suggesting these TEs have wide-spread regulatory potential within the developing human telencephalon. Many of the TEs enriched within pREs first emerged within mammalian common ancestors (8/17 subfamilies). Although some pREs overlap younger primate elements, including human-specific TEs, none were significantly enriched within either pREs or OCRs. While some young subfamilies likely cannot be classified in our dataset due to decreased mapping rates, others show comparable mapping to enriched Haplorhini TEs (Sup. Fig. 1A, see Methods).

The mature six-layered neocortex is composed of excitatory neurons that are born within the cortical ventricular zone (CTX) and inhibitory neurons that migrate tangentially into the cortex from the ganglionic eminences (GE) (Fig. 1A). Of the 17 enriched TEs, many are equally accessible within developing CTX and GE (Fig. 1D, Sup. Fig. 1B), with notable exceptions that are biased towards one region (e.g. MER130 and LTR9 in the CTX, X2a_DNA and MER66B in the GE). Many of these same TE subfamilies are enriched within CTX-specific or GE-specific pREs (Sup. Fig. 1C), suggesting some TEs are preferentially accessible during the development of excitatory or inhibitory neuron lineages.

### TE-derived sequences carry cell type-specific transcription factor footprints

Transcription factors (TFs) are expressed in region-specific gradients within the pallium and subpallium to promote the development and maturation of excitatory and inhibitory neuronal subtypes^51–55,15,56,43^. To elucidate the role of TEs in region-specific gene regulation, we first used Transcription factor Occupancy prediction By Investigation of ATAC-seq Signal (TOBIAS) to identify TF footprints within the human fetal telencephalon^57^. In brief, TOBIAS identifies significant dips in ATAC-seq signals that reflect high TF occupancy sites, which can then be matched to a given TF motif to predict binding (Fig. 2A-B). To capture highly-occupied, region-specific loci, we ran TOBIAS on merged ATAC-seq data from the developing cortex (CTX - somatosensory, visual, prefrontal, motor, parietal, and temporal) and the ganglionic eminences (GE - CGE, LGE, MGE). Given the overrepresentation of older TE families within pREs (Fig. 1C), we used the recently released enhanced hg38 TE annotations for all subsequent analyses, which recovered degenerated, ancient TE-derived sequences using comparative genomics (see Methods)^58^ .

**Figure 2.**
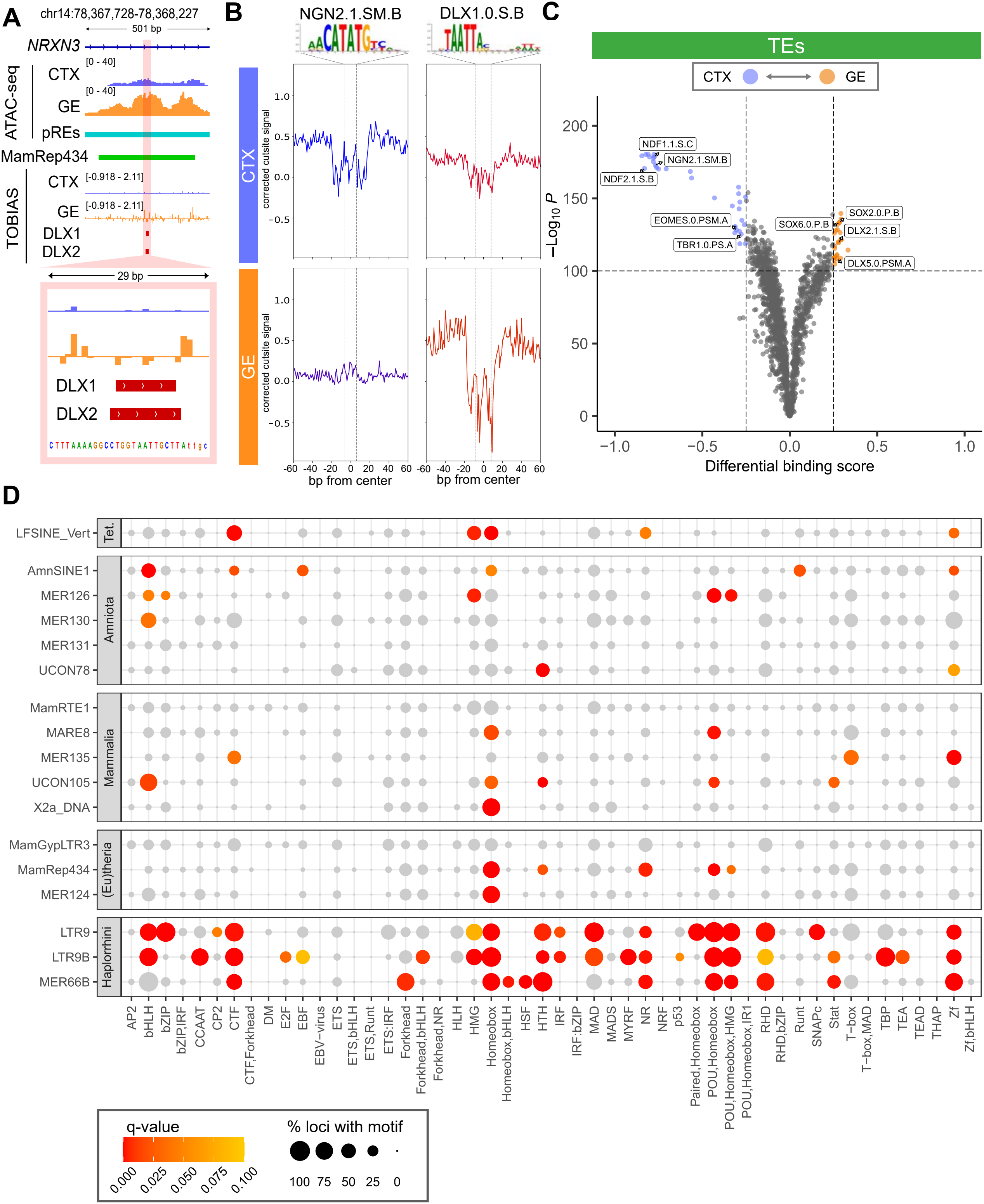
TEs integrated into existing tissue-specific transcription factor binding networks. **A.** Example of TOBIAS-called transcription factor footprints within a MamRep434 insertion inside *Neurexin 3* (*NRXN3)*. ATAC-seq accessibility within the merged cortex (CTX) and ganglionic eminences (GE). Lower accessibility than expected indicates occupancy by transcription factors. This locus is predicted to be bound by homeobox transcription factors Distal-Less Homeobox 1 and 2 (DLX1 and DLX2). **B.** Average TOBIAS-corrected cutsite signal within the CTX and GE for two HOCOMOCO transcription factor motifs that correspond to the excitatory neuron determinant Neurogenin 2 (NGN2, left) and the inhibitory neuron determinant Distal-Less Homeobox 1 (DLX1, right). **C.** Volcano plot of the average differential binding score between the CTX and GE for TOBIAS-called footprints within TE-derived sequences. Negative values represent increased occupancy of the motif within the CTX and positive values indicate increased occupancy within the GE. Motif sequences from HOCOMOCO (v14). **D.** HOMER motif analysis for TEs located within pREs over a GC-normalized background. TEs are sorted by oldest evolutionary clade in which they emerged (Tet = Tetrapoda, Amniota, Mammalia, (Eu)theria = Theria and Eutheria, Haplorrhini). Color represents Benjamini-Hochberg (q-value), with ≤ 0.1 considered enriched. Size represents the percentage of TE insertions that contain the identified motif. Motif enrichment is summarized by the transcription factor (TF) family annotated by HOMER, with the results from the lowest q-value reported for each family. TF families without any significantly enriched motifs not shown.

Within TE-provided sequences, motifs for TFs involved in excitatory neuron formation, such as Neurogenin-2, (NGN2, p-value =1.37E-173, differential binding score = -0.769) and Eomesodermin (EOMES, p-value = 5.42E-129, differential binding score = -0.305), were more highly bound within the CTX. Contrastingly, inhibitory neuron TFs like Distal-less homeobox 2 (DLX2, p-value = 3.83E-120, differential binding score = 0.279) and SRY-box transcription factor 6 (SOX6, p-value = 4.93E-134, differential binding score = 0.282), were more highly bound in the GE (Fig. 2C). This relationship also held true for footprints across all distal open chromatin regions (Sup. Fig. 2), indicating TE-derived sequences contribute to the same tissue-specific binding patterns observed genome-wide.

We then used HOMER (Hypergeometric Optimization of Motif EnRichment)^59^ to identify which transcription factor motifs were significantly over-represented within the 17 TE subfamilies enriched within pREs (Fig. 2D, q-value <0.1). TEs that arose within dry-nosed primates (LTR9, LTR9B, MER66B) are enriched for numerous transcription factor motifs, consistent with their young age and belonging to LTR-class retrotransposons. Intriguingly, homeobox transcription factors were enriched in 10/17 TE subfamilies, spanning all enriched evolutionary clades. Homeobox transcription factors are essential for both excitatory and inhibitory cortical development in mammals, with highly conserved roles in pallium and subpallium differentiation in vertebrates^42,20,60,61^ and neuronal identity in bilaterian animals^40^. Thus these TEs providing homeobox sequences, henceforth referred to as homeoTEs, are well positioned to alter the binding profile of these conserved transcription factors across large evolutionary time scales.

### HomeoTEs supplied highly conserved transcription factor binding sites near neuronal genes

We then asked which TE subfamilies are enriched at homeobox-bound footprints genome-wide in the developing human CTX and GE. For this analysis, we focused on bound motifs from well characterized cortical TFs, including 3 excitatory neuron TFs (Empty spiracles homeobox 1 and 2 - EMX1, EMX2 and LIM homeobox 2 - LHX2) and 7 inhibitory neuron TFs (Aristaless related homeobox - ARX, Distal-less homeobox 1, 2, and 5 - DLX1, DLX2, DLX5, GS homeobox 2 - GSX2, LIM homeobox 6 - LHX6, and Orthodenticle homeobox 2 - OTX2). Of the 10 homeoTEs identified within pREs, 6 were also significantly enriched at bound homeobox footprints (Fig. 3A, permutation p-value ≤0.05, 1,000 shuffles). The majority of these TEs are called as bound in both the CTX and the GE across multiple homeobox motifs, likely due to the high degree of sequence similarity across motifs. Two exceptions were UCON105 and X2a_DNA, which were respectively biased towards cortical and ganglionic TFs, reflecting their increased accessibility within these tissues (Fig. 1D, Sup. Fig. 1B-C). In addition to homeoTEs, 12 novel TEs were also enriched at predicted homeobox binding sites. Some of these TEs displayed high sequence bias, such as the enrichment of the LHX6 motif (5’-bYAATCARnn -3’) within the therian mammal TE MLT1K.

**Figure 3.**
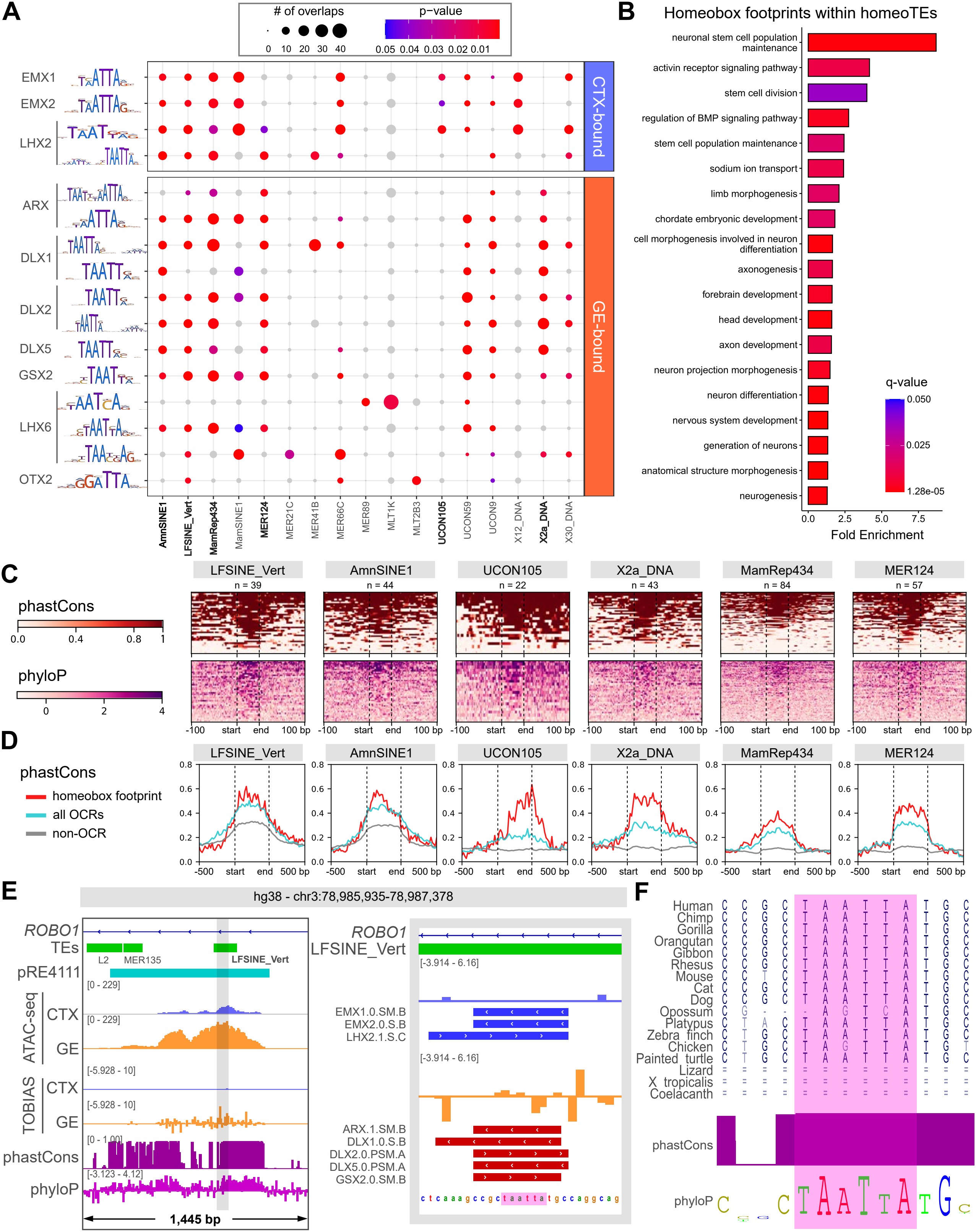
homeoTEs provide highly conserved homeobox TF binding sites near neuronal genes. **A.** TE subfamilies enriched at TOBIAS-called homeobox transcription factor footprints (permutation p-value ≤ 0.05, 1,000 permutations). Size represents the number of homeobox footprinted loci that overlap a given TE subfamily, color is permutation p-value. TE subfamilies highlighted in bold are also enriched within pREs (homeoTEs). TE annotations based on enhanced human TE annotations for hg38 from Matsushima et al (2024). Motifs are from HOCOMOCO (v14), with the tested motif shown for each row. **B.** GREAT gene ontology enrichment for homeobox transcription factor footprinted loci within homeoTEs (binomial adjusted p-value ≤ 0.05 and hypergeometric adjusted p-value ≤ 0.05). **C.** Heatmaps of phastCons and phyloP scores (vertebrate 100-way, UCSC genome browser) across homeobox transcription factor footprints (start and end) within homeoTEs. **D.** Average phastCons signal across the length of the TE insertion (start and end) for TE loci that contain homeobox footprints (red), all loci that lie within open chromatin regions (OCRs, blue), and loci not within OCRs (non-OCRs, gray). **E.** Example LFSINE_Vert insertion within intron 1 of *Roundabout guidance receptor 1* (*ROBO1*) that contains homeobox transcription factor footprints within the cortex (CTX) and ganglionic eminences (GE). Highlighted in pink is the 5’-TAATTA-3’ motif that is common to homeobox transcription factors. **F.** Representative organisms from the UCSC 100 vertebrate genome alignment at the 5’-TAATTA-3’ motif (pink) within LFSINE_Vert located in *ROBO1*.

To elucidate the impact of homeoTE insertions, we then used Genomic Regions Enrichment of Annotations Tool (GREAT)^62^ to identify candidate genes regulated by homeobox footprinted loci. We first generated a consensus set of TOBIAS-called, homeobox-bound loci by merging motifs that overlapped greater than 4 base pairs. GREAT on this consensus set revealed bound homeoTEs are predicted to influence relevant neurodevelopmental pathways (Fig. 3B), such as neuronal stem cell population maintenance (GO:0097150 6/23 genes, binomial adjusted p-value = 2.01E-05, hypergeometric adjusted p-value = 5.946E-04), axonogenesis (GO:0007409, 21/439 genes, binomial adjusted p-value = 0.023, hypergeometric adjusted p-value = 0.010), and neuron differentiation (GO:0030182, 55/1370 genes, binomial adjusted p-value = 0.018, hypergeometric adjusted p-value = 5.627E-04).

Given that homeoTEs first arose within ancient tetrapod, amniote, and mammalian ancestors, we then asked whether these homebox footprinted loci are shared among vertebrate species. Using the UCSC genome browser 100-way vertebrate species alignment^63^, we found homeoTE-provided footprints tended to occur within highly conserved genomic regions (Fig. 3C). As these TE subfamilies are still detectable within the human genome despite neutral evolution for hundreds of millions of years (Fig. 1C), it is expected that they would have some degree of sequence conservation. Strikingly, within a given TE subfamily, loci that contain homeobox footprints are more highly conserved than loci that overlap closed chromatin or OCRs as a whole (Fig. 3D). This suggests for a given subfamily, TE insertions that recruit homeobox TF binding are under greater evolutionary constraint, consistent with purifying selection.

One example of a highly conserved, homeobox-footprinted locus is an LFSINE_Vert insertion within intron 1 of *Roundabout guidance receptor 1* (*ROBO1)* (Fig. 3E-F). ROBO1 is a deeply conserved cell signaling molecule important for axon guidance and neurogenesis across multiple vertebrate species^64,65,7^. This LFSINE_Vert insertion within *ROBO1* falls within a human pRE that is highly accessible within the developing GE and contains numerous TOBIAS-called homeobox footprints (Fig. 3E). This LFSINE_Vert sequence harbors the core 5’-TAATTA-3’ motif that is recognized by many homeobox transcription factors (Fig. 3A,E). The UCSC 100 vertebrate genome alignment shows these TAATTA base pairs are highly conserved across multiple species, such as painted turtles, zebra finches, cats, dogs, mice, and primates (Fig. 3F). Altogether, this suggests homeoTE insertions contributed homeobox transcription factor binding in human corticogenesis, with a subset of these loci becoming fixed across generations of purifying selection in highly divergent vertebrate and mammalian species.

### Homeobox TFs bind homeoTE-provided motifs in the developing mouse telencephalon

While TOBIAS can identify highly occupied sequences within ATAC-seq data, it cannot distinguish between TFs that recognize similar motifs. Given the high conservation of homeoTE loci, we therefore turned to the embryonic mouse ganglionic eminences, where the genome-wide binding profiles of 7 homeobox TFs (ARX, DLX1, DLX2, DLX5, GSX2, LHX6, and OTX2) were recently deeply characterized by ChIP-seq^43^ at embryonic day (E) 13.5. Nearly one-third (29.85%) of consensus distal binding sites substantially overlapped annotated TE sequences, with about 20% of distal peaks colocalizing with TEs for any individual TF (Fig. 4A, See Methods). Consensus homeobox TF peaks were significantly enriched for many of the same TE subfamilies identified in human pREs and homeobox footprints (Fig. 4B, permutation p-value ≤0.05, 1,000 shuffles), with the majority of overlaps belonging to the mammalian homeoTE, MamRep434 (56 loci).

**Figure 4.**
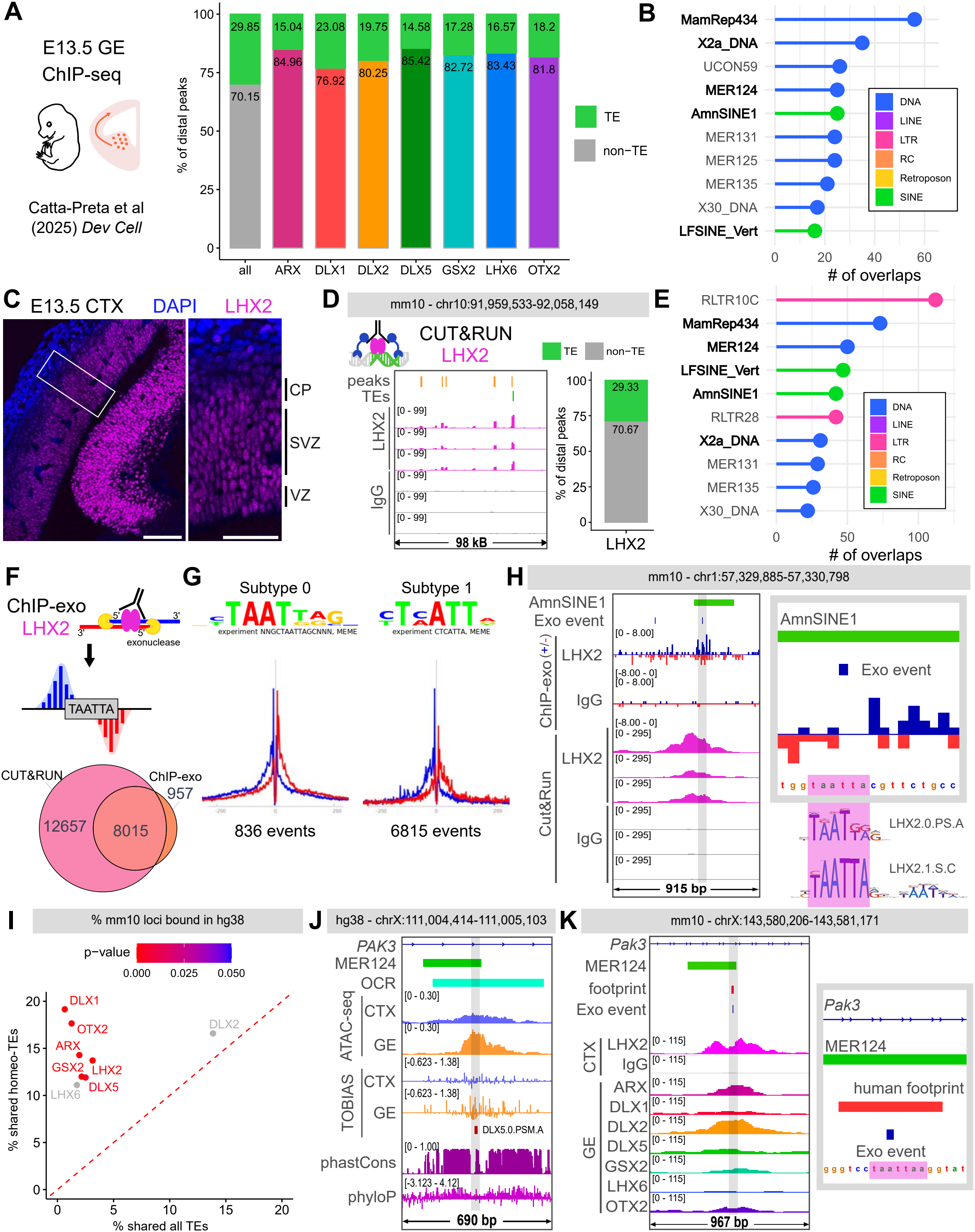
HomeoTEs recruit homeobox transcription factors within the developing mouse telencephalon. **A.** Catta-Preta et al (2025) ChIP-seq dataset of homeobox transcription factors (TFs) from the embryonic day (E) 13.5 mouse ganglionic eminences (GE). Proportion of distal homeobox TF peaks that overlap with annotated transposable elements (TE, green), comparing individual TF peaks to a merged consensus of all homeobox TF peaks (all). **B.** Top 10 most abundant TE subfamilies enriched within consensus distal homeobox TF peaks in the GE (permutation p-value ≤ 0.05, 1,000 shuffles, bold = homeoTE subfamilies). **C.** LHX2 immunohistochemistry within the E13.5 mouse cortex (CTX) (Blue = DAPI, magenta = LHX2, scale bars = 100 microns). LHX2 is expressed across multiple cortical subregions (CP = cortical plate, SVZ = subventricular zone, VZ = ventricular zone). **D.** CUT&RUN for LHX2 within the E13.5 mouse CTX. Left - Representative browser shot of LHX2 peaks across 3 replicates compared to control IgG. Right - Percentage of LHX2 peaks that overlap TEs (green). **E.** Top 10 most abundant TE subfamilies enriched within distal LHX2 binding sites in the CTX (permutation p-value ≤ 0.05, 1,000 shuffles, bold = homeoTE subfamilies). **F.** ChIP-exonuclease (ChIP-exo) for LHX2 within the E13.5 mouse CTX. Overlap of all ChIP-exo and CUT&RUN called peaks. **G.** Two LHX2 motifs identified around ChIP-exo crosslinking events by ChExMix. **H.** Example LHX2 ChIP-exo crosslinking event within AmnSINE1, upstream of *SATB Homeobox 2 (Satb2)*. Highlighted in pink is the 5’-TAATTA-3’ motif common to homeobox TFs, with LHX2’s known motifs underneath (HOCOMOCO). **I.** Percentage of mouse homeobox TF binding sites within TEs that are also called as footprinted by the same TF in the human telencephalon. Color = Fisher’s exact test, p ≤ 0.05, red dashed line is y = x. **J.** Example MER124 insertion within *P21 (RAC1) Activated Kinase 3* (*PAK3)* that is accessible within the developing human telencephalon and called as footprinted by DLX5 in the GE. **K.** Left - Orthologous locus to J in the mouse genome, in which the same MER124 insertion is bound by LHX2 in the cortex and by ARX, DLX2, GSX2, and OTX2 in the GE. Right - zoom in on LHX2 ChIP-exo event at this locus, with the common homeobox TF motif highlighted in pink.

We then tested if this pattern also held true for homeobox TFs in glutamatergic neurons by performing CUT&RUN for LHX2 in the developing mouse cortex (Fig. 4C-E). LHX2 is a fundamental, highly conserved transcription factor for the development of rostral structures, such as the eyes, nose, and forebrain^55,41,66^. LHX2 is crucial for the specification of cortical glutamatergic neurons and is expressed across neurogenesis^20,55,67^, but its binding within the mouse neocortex has only been characterized in E12.5, which primarily consists of neural progenitors and newborn layer VI neurons^68,69^. We deeply characterized LHX2’s binding in the E13.5 mouse cortex (Fig. 4C), which contains neural progenitors, maturing layer VI neurons, and newborn layer V neurons. Across 3 replicates, we identified 20,668 high confidence LHX2 consensus peaks, the majority of which were localized to distal intergenic and intronic regions (Sup. Fig. 3A). Of the 17,708 distal LHX2 peaks, 29.33% substantially overlapped annotated TE-derived sequences (Fig. 4D). Of these TE-derived LHX2 binding sites, homeoTE subfamilies were significantly enriched (Fig. 4E, permutation p-value ≤0.05, 1,000 shuffles). Surprisingly, the most abundant TE subfamily enriched at LHX2 peaks was RLTR10C (112 loci), a young LTR retrotransposon that emerged within the Mus genus (typical mice)^44^. Indeed, LHX2 is highly bound across the majority of the 1,850 RLTR10C loci annotated within the mm10 mouse genome (Sup. Fig. 3B), indicating this young TE subfamily is a major contributor of LHX2 binding sites in mice. Altogether, these results suggest homeoTEs recruit homeobox transcription factors for both excitatory and inhibitory neuron development.

ChIP-seq and CUT&RUN peaks are much broader than the 6-15 base pair motifs transcription factors recognize, potentially obscuring the evolutionary origins of their binding sites. To identify specific sequences occupied by LHX2, we performed ChIP-exonuclease (ChIP-exo) in the developing mouse cortex (Fig. 4F). ChIP-exo can identify near base pair resolution of protein crosslinking events, allowing for high confidence identification of TF recognition motifs^70,71^. Of the 8,972 LHX2 ChIP-exo crosslinking events identified in the E13.5 CTX, 8,015 (89.33%) overlapped with our LHX2 CUT&RUN peaks (Fig. 4F). LHX2 events were highly enriched for two motifs, subtype 0 (5’-NNGCTAATTAGCNNN-3’) and subtype 1 (5’-CTCATTA-3’) (Fig. 4G), which are concordant with LHX2’s known motifs^72^. We then used Find Individual Motif Occurrences (FIMO)^73^ to pinpoint TE-derived motif sequences neighboring ChIP-exo events. For the 1,718 TE loci called within both CUT&RUN and ChIP-exo, the majority of identified motifs fell completely within a TE-derived sequence (subtype 0 = 82.00%, subtype 1 = 80.48%). These LHX2-bound motifs were also significantly enriched within homeoTEs (Fisher’s exact test, subtype 0: p-value = 4.925e-72, odds ratio = 29.618, 68 TE loci, subtype 1: p-value = 7.653e-70, odds ratio =28.360, 67 loci). GREAT associated many of these homeoTE-provided motifs with relevant neuronal genes (Sup. Fig. 3C), such as within an AmnSINE1 insertion 352kb upstream of *SATB Homeobox 2* (*Satb2),* a transcriptional regulator that specifies excitatory cortical neurons that project within the corpus callosum^74,75^ (Fig. 4H). This AmnSINE1 locus has been previously found to have enhancer activity within the developing mouse cortex, becoming highly active at E13.5^76^. The 5’-TAATTA-3’ sequence within AmnSINE1 that intersects a LHX2 ChIP-exo event is highly conserved among therian mammals (Sup. Fig. 3D) and also accessible within the human cortex (Sup. Fig. 3E), supporting a shared role in cortical development.

Previous studies have found transcription factor occupancy often varies between species, with TEs providing many species-specific binding sites^35^. We then tested if this held true for homeoTE-provided motifs by comparing loci bound in the developing mouse telencephalon to those called as footprinted by the same TF in the human telencephalon (Fig. 3, Fig4I). For a given homeobox transcription factor, only about half of TOBIAS-called loci within TEs successfully lifted over from between human and mouse genome assemblies (Sup. Fig. 3F). Of these mapped sequences, homeoTE-provided loci were significantly more likely to be bound in both human and mouse for ARX, DLX1, DLX5, GSX2, LHX2, and OTX2 (Fig. 4I, Fisher’s exact p≤0.05) compared to other TE-derived footprints. Many human footprints within homeoTEs also show accumulation of homeobox TF ChIP-seq and CUT&RUN signals in the mouse ganglionic eminences and cortex, with some loci recruiting multiple homeobox TFs across both tissues (Sup. Fig. 3G).

Shared human and mouse binding sites often occurred within or near essential neuronal genes, such as within the X-linked intellectual disability gene *P21 (RAC1) Activated Kinase 3* (*PAK3)*^77^ (OMIM #300558) that is highly expressed across cell types during corticogenesis. *PAK3* harbors an intronic MER124 insertion that is highly accessible within the developing human cortex and ganglionic eminences and is footprinted by DLX5 in the GE (Fig. 4J). In mice, this same locus is highly bound by multiple TFs in the ganglionic eminences and by LHX2 within the cortex, with an LHX2 ChIP-exo event directly overlapping the called footprint (Fig. 4K). Overall, these results demonstrate homeoTEs directly recruit homeobox transcription factors to neurodevelopmental genes *in vivo* and suggest they play an unusually conserved regulatory role among TE-provided transcription factor binding sites.

### The therian mammal DNA transposon MamRep434 acts as a neuronal enhancer *in vivo*

MamRep434 is a Tc1 Mariner DNA transposon proposed to have emerged within therian mammals (placental mammals and marsupials)^44^ and is consistently enriched across both human and mouse homeobox TF binding datasets (Figs. 1-4). To elucidate the origins of MamRep434’s recruitment of homeobox TFs, we then used FIMO to identify enriched motifs within MamRep434’s consensus sequence, which represents the most common sequence for MamRep434 across organisms and is thus an approximation of MamRep434’s ancestral sequence. We found MamRep434’s consensus sequence contains multiple predicted homeobox binding sites, including two full 5’-TAATTA-3’ motifs (Fig. 5A). This sequence is predicted to be recognized by classical homeobox transcription factors (LHX2, DLX1, GSX1) as well as homeobox transcription factors that contain POU domains, such as POU3F2 (BRN2) and POU3F4 (BRN4) and POU5F1 (OCT4)^78^ . Homeobox footprints within the human telencephalon (Fig. 3) consistently align to the 2nd TAATTA site of the consensus sequence (Fig. 5B), suggesting these binding motifs may have been provided by an ancestral MamRep434 copy.

**Figure 5.**
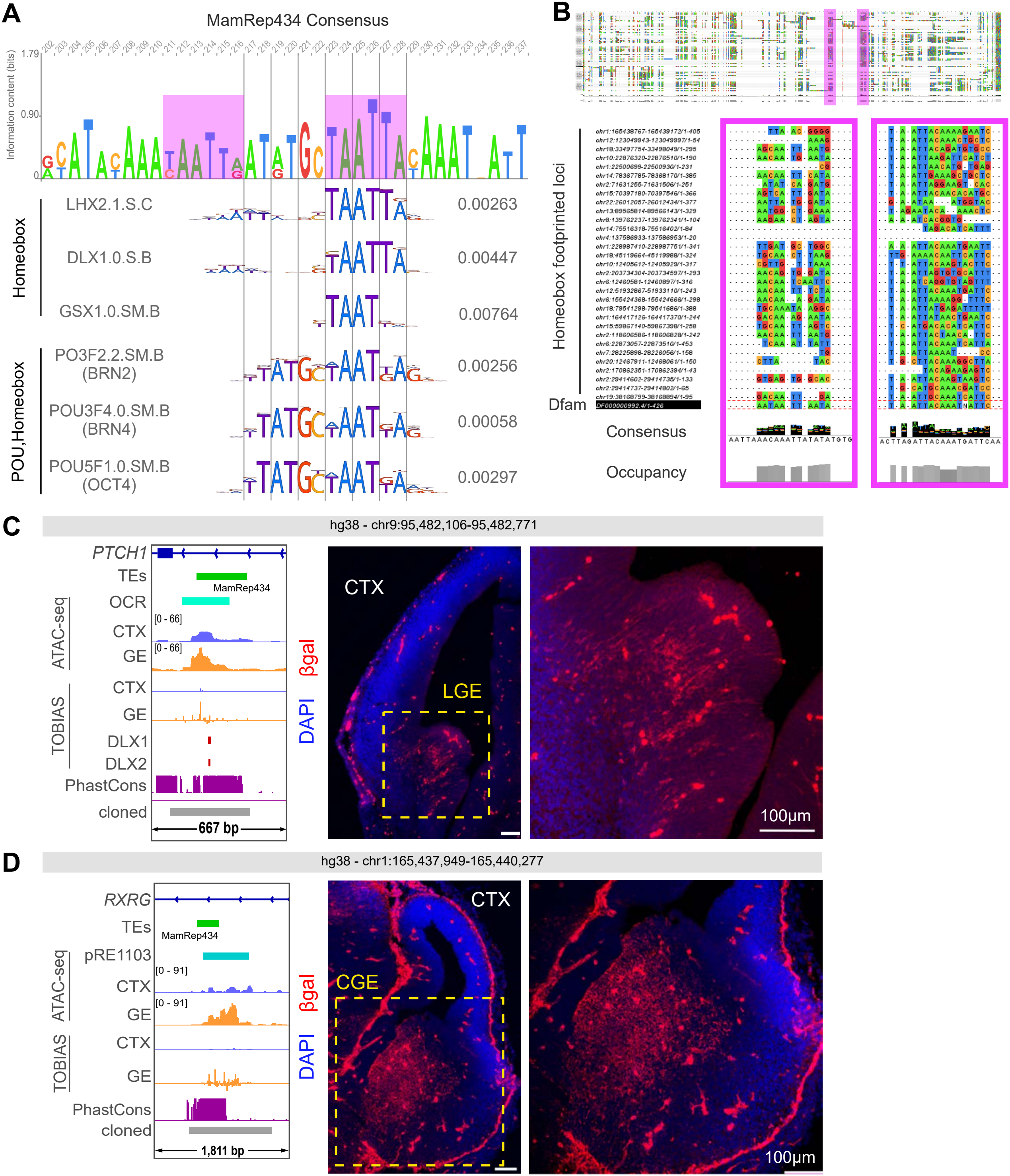
The therian mammal TE MamRep434 acts as a ganglionic eminence enhancer. **A.** Enriched motifs identified by FIMO within the consensus model for MamRep434 (Dfam, HOCOMOCO v14). Two 5’-TAATTA-3’ motifs within MamRep434’s consensus sequence are highlighted in pink and align to homeobox and POU,homeobox class transcription factor (TF) motifs. Adjusted p-values for individual motifs on the right. **B.** Multiple sequence alignment of MamRep434 loci that contain homeobox TF footprints in the human telencephalon with MamRep434’s consensus sequence (Dfam), visualized in Jalview. 5’-TAATTA-3’ motifs present within the consensus are highlighted in pink. **C.** Left - IGV browser shots of a MamRep434 insertion within intron 3 of *Patched 1 (PTCH1)*, which is accessible in the developing human cortex (CTX) and ganglionic eminences (GE), predicted to be bound by DLX1 and DLX2 by TOBIAS, and highly conserved. Region cloned in gray. Right - beta-galactosidase (βgal) reporter expression in the embryonic day (E) 13.5 mouse brain. Lateral ganglionic eminence (LGE) outlined in yellow, with the zoomed in region on the far right. Scale bars represent 100 microns, βgal = red, DAPI = blue. **D.** Left - IGV browser shots of a MamRep434 insertion within intron 1 of *Retinoid X Receptor Gamma (RXRG)*, which is highly accessible in the developing human ganglionic eminences (GE), falls within a predicted regulatory element (pRE), and is highly conserved. Region cloned in gray. Right - beta-galactosidase (βgal) reporter expression in the embryonic day 13.5 mouse brain. Caudal ganglionic eminence (CGE) outlined in yellow, with the zoomed in region on the far right. Scale bars represent 100 microns, βgal = red, DAPI = blue.

Given the similarity between human and mouse transcription factor expression during corticogenesis, we then tested MamRep434’s ability to activate gene expression *in vivo* using transgenic mice (Fig. 5C-D). Briefly, we cloned the human sequences of two candidate MamRep434 enhancer loci upstream of the mouse minimal heat shock 68 (*Hsp68*) promoter coupled to a LacZ (β-galactocidase) reporter, as previously described^79,80^. These constructs were then injected into fertilized mouse oocytes and the resulting pups were analyzed at E13.5 for LacZ expression. Both tested MamRep434 loci showed reporter expression within the developing mouse GE, reflecting their high accessibility in the human GE (Fig. 5C-D).

Each MamRep434 insertion was active in a distinct GE subregion. The MamRep434 insertion within intron 3 of of the sonic hedgehog receptor *Patched 1* (*PTCH1*) displayed high reporter expression in the subventricular zone of the lateral ganglionic eminence (LGE), which gives rise predominantly to striatal medium spiny neurons and olfactory bulb interneurons^81^ (Fig. 5C). Contrastingly, the MamRep434 insertion within intron 1 of the *Retinoic Acid Receptor Gamma* (*RXRG)* was highly expressed within the ventricular and subventricular zones of the caudal ganglionic eminence (CGE), the source of roughly 30% of cortical interneurons including VIP- and reelin-expressing subtypes^81^ (Fig. 5D). Because the LGE and CGE generate distinct GABAergic populations, this regionalized activity indicates these MamRep434 insertions can drive gene expression in a subregion-specific manner.

## DISCUSSION

In this study, we investigated the contribution of TEs to cis-regulatory elements in the developing human telencephalon. We found that 17 TE subfamilies are enriched in predicted telencephalic enhancers and are predominantly ancient, with their sequences first emerging within tetrapod, amniote, mammalian, and haplorhine common ancestors ∼400-55 million years ago. Our screen recovered MER130 and AmnSINE1, two subfamilies previously shown to act as neocortical enhancers in mice^38,39^, supporting the validity of the approach and demonstrating these elements’ deeply conserved roles in corticogenesis. The remaining 15 subfamilies have not been previously implicated in telencephalon development. Motif analysis and transcription factor footprinting revealed many of these TEs recruit homeobox transcription factor binding and we refer to these 10 TE subfamilies – LFSINE_Vert, AmnSINE1, MARE8, UCON105, X2a_DNA, MamRep434, MER124, LTR9, LTR9B, and MER66B – as homeoTEs.

Four lines of evidence indicate that homeoTE-provided DNA sequences are functional components of cortical cis-regulatory networks. (A) We see evidence of purifying selection on TF-occupied DNA sequences, as homeobox-footprinted TE insertions are more conserved than insertions lacking a homeobox TF footprint and within closed chromatin. (B) Genes nearest to homeobox footprinted TEs are overwhelmingly involved in various neurodevelopmental processes, including neural stem cell pool maintenance and neuron differentiation. (C) We see direct homeoTE binding for five homeobox TFs in mouse ganglionic eminence ChIP-seq data^43^ and LHX2 in our cortical CUT&RUN data. Further, ChIP-exo resolves LHX2 binding directly to TE-provided 5’-TAATTA-3’ sequences, a core component of homeobox motifs. And (D) we find two human MamRep434 insertions act as neuronal enhancers in the developing E13.5 mouse telencephalon *in vivo,* in addition to a previously validated AmnSINE1 locus^76^. Altogether, these findings suggest that homeobox TF binding of these elements in the telencephalon has been maintained since at least the human–mouse divergence, identifying TEs as a potent source of deeply conserved, rather than solely lineage-specific, regulatory sequence for corticogenesis.

Transposable elements aim to expand their copy number within organismal genomes. Thus, TEs often recruit host transcription factors that are active within the germline or during early embryogenesis to facilitate their transposition within cells that will be inherited by subsequent generations. Co-option of TE-provided binding sites for pluripotency transcription factors like OCT4 (POU5F1) has been well documented within the early mouse and human embryo and appears to be a common strategy for LTR-type elements^34,82,83^. Intriguingly, we also observe enrichment of POU-homeobox motifs within homeoTEs, particularly for younger, LTR-type haplorhine elements like LTR9, LTR9B, and MER66B but also within the mammalian DNA elements MamRep434 and UCON105. We additionally found an OCT4 recognition motif is present within the consensus sequence of MamRep434, overlapping the same homeobox motif utilized within the developing cortex. The sequence similarity between homeobox and POU-homeobox recognition motifs could thus partially explain why homeoTEs rapidly expanded within mammalian genomes, allowing them to become repurposed for corticogenesis. Further testing is required to elucidate the nature of this relationship, such as demonstrating POU-homeobox recruitment to these sites during early embryogenesis.

When, and how, were these ancient elements put to cis-regulatory use? Most enriched TE subfamilies first emerged within mammalian ancestors, the only clade with a neocortex, but the oldest arose in the ancestors of tetrapods and amniotes. This suggests TE insertion and regulatory co-option can be separated by hundreds of millions of years. Others have suggested this may be due to ancient TEs acquiring regulatory potential over time by accumulating mutations of “proto-motifs” that matured into transcription factor binding sites, rather than directly supplying them as observed for younger elements^34^. The presence of mature homeobox binding motifs within MamRep434’s consensus sequence, our best approximation of its ancestral form, challenges this notion. However, subfamily age is only an upper bound on the age of individual insertions, which can be found only in certain clades if a subfamily remained active or if copies were lost in other lineages. Insertion loss may be particularly relevant for the many enriched subfamilies that are DNA transposons, which mobilize by cut-and-paste excision and can vacate a locus in one lineage while persisting in another^84^. Separating when these insertions arose and were lost from when they were put to regulatory use will therefore require examining individual insertions across species, alongside comparative maps of chromatin accessibility in non-mammalian amniotes.

HomeoTEs are used by both excitatory and inhibitory neuron lineages: within the human telencephalon, they overlap predicted enhancers accessible in both the pallium, where excitatory neurons are born, and within the subpallial ganglionic eminences, where inhibitory neurons are born. This pattern holds true within the developing mouse telencephalon: the same homeoTEs that are bound by excitatory neuron determinants like LHX2 in the cortex are bound by inhibitory neuron determinants like DLX2 in the ganglionic eminence. Not only are the same TE subfamilies enriched in both tissues, these lineage-determining TFs often bind the same locus and are near genes expressed in both lineages. This dual use is unusual, as enhancers are typically cell type-specific^15^ and TE-derived cis-regulatory elements in particular tend to supply cell-type- and lineage-specific binding sites^85,35^. Our findings also contrast what has been previously reported in adult mouse cortex, which posits MamRep434 as an excitatory-specific cis-regulatory element^86^. This dual usage may be inherent to homeoTE’s proclivity to become cortical cis-regulatory elements, as insertions could introduce regulatory novelty within both excitatory and inhibitory neurons without biasing innovation to one cell type. Given that an imbalance between cortical excitatory and inhibitory neuron signaling is associated with neurodevelopmental and neuropsychiatric disorders^87,88^, flexible homeoTE insertions that are active in both tissues may be unusually well tolerated and thus preferentially retained.

The co-option of TEs into cis-regulatory elements was recently characterized in the developing human cerebellum of the hindbrain, where they found twelve TE subfamilies are enriched within cell-type-specific enhancers^89^. Notably, these subfamilies span a similar age range to those we identify in the telencephalon, with the youngest also emerging in Haplorhini. Some of the same TE subfamilies employed in the cerebellum were also enriched in our dataset, such as MER130, MamRTE1, and LTR9B. These commonalities may be due to overlapping transcriptional code between these two regions^90^, but it is unclear if this shared regulatory logic extends to specific TE insertions. In contrast to our finding of highly conserved binding sites within the telencephalon, this study found species-specific TE insertions drove gene expression divergence within primates through analysis of the endogenous retrovirus HERVL^89^. Orthologous HERVL copies are found within euarchontoglires (rodents, lagomorphs, and primates), indicating it first emerged around 83.5 million years ago^45^. While evolutionarily ancient, many HERVL insertions accessible within the human cerebellum lacked orthologous loci in other primates. We instead find human homeoTE insertions tend to be highly conserved among mammals, which may reflect the distinct evolutionary histories and developmental origins of the cortex and the cerebellum^91^, or the particular constraint imposed by the deep conservation of the homeobox networks patterning the cortex.

We did not identify any telencephalon-enriched TEs younger than dry-nosed primates within our study, which may be due to a limitation of using short read sequencing. Some younger clades have comparable mapping rates to older TEs yet are not enriched within pREs, while others cannot be resolved in our current dataset. The enrichment of ancient subfamilies within pREs is unlikely due to highly conserved VISTA enhancers being used to train the pRE identification model^31^, as 16 of the 17 subfamilies were also enriched across all distal OCRs. We also note that phastCons and phyloP scores are computed only across species whose sequence aligns to a given region, so a high score indicates constraint among the represented species rather than presence across all vertebrates examined. Additionally, the comparison of homeoTEs between mice and humans is not precisely stage-matched, as the human dataset was collected at 14-19 gestational weeks, which includes the birth and maturation of both deep layer and upper layer cortical neurons. In contrast, profiling of homeobox binding in mice has largely been done at E13.5, during the birth of deep layer excitatory neurons. This could lead to us underestimating the degree of overlap between these two species. Despite these limitations, our results point to ancient TEs as a potent substrate for building conserved regulatory programs in telencephalon development.

## METHODS

### Ethics statement

All human and animal work was conducted under protocols approved by the Cornell University Institutional Review Board (IRB) and Institutional Animal Care and Use Committee (IACUC).

### Transposable element annotations and subfamily enrichment

TEs enriched within human pREs and OCRs were identified using hg38 TE annotations from RepeatMasker (RepeatMasker open-4.0.6 -Dfam 2.0, http://www.repeatmasker.org/). Repeats annotated as simple, low complexity, RNA, snRNA, scRNA, rRNA, tRNA, srpRNA, satellite, or unknown were excluded from analysis. Given the large representation of ancient TE subfamilies within pREs and OCRs, all other analyses used enhanced TE annotations derived from ancestral genome reconstructions, which recovered TE-derived fragments within the hg38 and mm10 genome^58^. To prevent TE fragments from over-inflating subfamily enrichment, loci of the same subfamily within 10 base pairs or less of one another were combined into one annotation using bedtools merge (v2.31.1)^92^.

Enriched TE subfamilies were determined by permutation shuffling, using a previously developed shuffling method in which tested regions were randomly shuffled 1,000 times, keeping the chromosome and distance to nearest transcription start site constant to account for TE insertional biases^93^. For pREs, OCRs, ChIP-seq, and CUT&RUN signal, TE loci were considered overlapping using a 80% cut off, i.e. either the TE covers ≥80% of the tested region or ≥80% of the TE’s total length fell within the tested region. For TOBIAS footprinting analysis, 100% of the footprinted motif had to lie within the annotated TE sequence. TE subfamily enrichment was considered significant if the permutation p-value ≤ 0.05 and the number of overlapping annotations was ≥ 12.

### ATAC-seq analysis and transcription factor footprinting of developing human telencephalon

ATAC-seq in the fetal telencephalon was performed by a previous study, in which they identified distal open chromatin regions (OCRs) and predicted cis-regulatory elements (pREs) active in the ganglionic eminences and cerebral cortex^31^. 50 bp paired-end reads from pallial (prefrontal cortex, somatosensory cortex, motor cortex, parietal lobe, and temporal lobe) and subpallial (caudal, medial, and lateral ganglionic eminences) regions collected at 14-19 gestational weeks were aligned to the hg38 genome using bowtie2 (v2.5.1) using the settings “--very-sensitive-local --no-unal --no-mixed --no-discordant --phred33”. To get the average accessibility profile of each tissue, bam files were then merged by region and aligned reads were then filtered for high mapping quality (MAPQ ≥20). Accessibility was then visualized using Interactive Genomics Viewer (IGV) by generating bigwigs using Deeptools bamCoverage and normalized to counts per million mapped reads.

Transcription factor footprints were identified in the merged cortex and ganglionic eminence samples using TOBIAS (Transcription factor Occupancy prediction By Investigation of ATAC-seq Signal, v0.17.3)^57^ with human transcription factor motifs from HOCOMOCO (HOmo sapiens COmprehensive MOdel COllection, v14)^72^. Differentially bound motifs within the cortex and the ganglionic eminences were identified using TOBIAS BINDetect across all distal OCRs or within TE sequences that overlap OCRs. Relevant cortical homeobox footprints that overlapped each other by 4 or more base pairs were then merged using bedtools (v2.31.1)^92^ to generate a consensus file of bound loci. Associated gene terms for consensus homeobox footprinted loci were identified using rGREAT (Genomic Regions Enrichment of Annotations)^62,94^. Conservation of consensus homeobox footprinted loci was assessed using phastCons and phyloP scores across 100 vertebrate genomes downloaded from the UCSC genome browser^63^ and visualized with deeptools (v4.0.0)^95^.

### Motif enrichment

Motifs enriched within TE families that overlapped pREs were identified using HOMER (v5.1), searching within the portion of the TE that intersected the pRE. Enrichment was calculated against a GC-normalized background for hg38. Motifs enrichment was summarized for each transcription factor family classified by HOMER and were considered significantly enriched if at least one family member had a Benjamini-Hochberg q-value ≤ 0.1.

### Analysis of homeobox transcription factors in the mouse ganglionic eminences

Mouse mm10 ChIP-seq peaks of homeobox transcription factors from the E13.5 ganglionic eminences were downloaded from the Gene Expression Omnibus (GEO) GSE222183^43^. After removing blacklisted genomic regions^96^, peaks were then filtered for distal loci that were greater than 2 kilobases away from nearest transcription start site in either direction and not located within an exon using ChIPseeker (v1.42.1)^97^. Individual homeobox transcription factor binding sites were compared with distal consensus loci that were previously defined in Supplementary Table 1 of Catta Preta et al (2025), filtering for clusters that contained at least one homeobox transcription factor^43^. Processed mm10 bigwigs were downloaded from the deposited UCSC genome browser track hub (https://github.com/NordNeurogenomicsLab/Publications/tree/master/Catta-Preta_DevCell_2024). Comparison to human binding sites were done using LiftOver from the UCSC genome browser with default settings^98,99^.

### LHX2 CUT&RUN

CUT&RUN for LHX2 was performed using a modified version of the original published protocol^100^. Wild-type cortices from embryonic day 13.5 mice (Crl:CD1(ICR), Charles River Laboratories) were dissected in ice cold PBS, with 1 embryo per immunoprecipitation reaction. Cells were dissociated by dounce homogenizing on ice for 15 strokes using a loose pestle in Buffer 1 (300mM sucrose, 60mM KCl, 15mM NaCl, 15mM Tris-HCl, pH 7.5, 5mM MgCl2, 0.1mM EGTA, 1mM DTT, 1.1mM PMSF, 1X cOmplete Mini EDTA-free protease inhibitor (Roche #1183617001)) and then lysed on ice for 10 minutes in buffer 2 (300mM sucrose, 60mM KCl, 15mM NaCl, 15mM Tris-HCl, pH 7.5, 5mM MgCl2, 0.1mM EGTA, 1mM DTT, 1.1mM PMSF, 1X Roche cOmplete Mini EDTA-free protease inhibitor, 0.2% NP-40). Cells were pelleted at 600xg at 4°C, then rinsed twice in 100 uL cold wash buffer (20mM HEPES pH 7.5, 150mM NaCl, 0.5 mM spermidine, 1X Roche cOmplete Mini EDTA-free protease inhibitor). Cells were then resuspended in 100 uL cold wash buffer and then incubated for 10 minutes with 10 uL of Concanvalin A magnetic beads (Cell Signaling Technology #93569) activated in bead activation buffer (20mM HEPES pH 7.9, 10mM KCl, 1 mM CaCl2, 1 mM MnCl2). Beads and cells were then resuspended in 50 uL of cold antibody buffer (20mM HEPES pH 7.5, 150mM NaCl, 0.5 mM spermidine, 1X Roche cOmplete Mini EDTA-free protease inhibitor, 0.01% digitonin (Invitrogen #BN2006), 2 mM EDTA) and intubated with 1:100 primary antibody (Rabbit anti-LHX2 - Abcam #ab184337 or Rabbit IgG - Cell Signaling Technology #2729) overnight at 4°C on a nutator. The following day, beads were washed twice with 250 uL of cold digitonin buffer (20mM HEPES pH 7.5, 150mM NaCl, 0.5 mM spermidine, 1X Roche cOmplete Mini EDTA-free protease inhibitor, 0.01% digitonin). Beads were then resuspended in 50 uL of digitonin buffer and incubated with 2.5 uL pA-MNAse (Kind gift from Patrick Murphy at Cornell University) and incubated for 10 minutes at room temperature on a nutator. Beads were then washed again twice with 250 uL of cold digitonin buffer and resuspended in 50 uL of cold digitonin buffer. 1 uL of 100mM CaCl2 was then added to the beads to activate the pA-MNase and the mixture was incubated at 4°C for 2 hours. The reaction was then stopped with 33 uL of STOP buffer (340 mM NaCl, 20 mM EDTA, 4 mM EGTA, 50 ug/mL glycogen, 50 ug/mL RNAse A) and incubated for 10 minutes at 37°C. Eluted DNA was then purified by vortexing with an equal volume of phenol-chloroform (Invitrogen #15593-031), centrifuged for 5 minutes at 16,000 x g, and the aqueous phase transferred to a fresh tube with 1 uL 20 mg/mL glycoblue, 1/10th volume of 3M sodium acetate, and 3 volumes of 100% ethanol and frozen overnight at -20°C. The next day, samples were spun at max speed for 30 minutes, rinsed with 1 mL of 70% cold ethanol, and then left to air dry. DNA was then resuspended in 20 uL of TE buffer (10 mM Tris-HCl pH 8.0, 1 mM EDTA) and heated at 37°C for 5 minutes.

### LHX2 CUT&RUN library preparation, sequencing, and analysis

CUT&RUN libraries were prepared using NEBNext® Ultra™ II DNA Library Prep Kit for Illumina (NEB #E7645S) using a 1:50 dilution of adapters (NEB #E7395S) and PCR amplified for 17 cycles. Libraries were then cleaned without size selection using 65uL SparQ PureMag beads (QuantaBio #95196-005), analyzed using Agilent 5200 Fragment Analyzer, then pooled to an equimolar ratio and size selected using 1X SparQ beads. Sequencing of 80bp paired-end reads was performed by the Cornell University BRC Epigenomics Facility (RRID:SCR_021287) on the Element Biosciences AVITI24. Paired-end reads were first adapter and quality trimmed by TrimGalore (v0.6.5)^101^ then aligned to the mm10 genome using bowtie2 (v2.5.1) using the settings “bowtie2 -p 4 --local --very-sensitive-local --no-unal --no-mixed --no-discordant --phred33 -I 10 -X 700”. Duplicated reads were then removed with Picard MarkDuplicates (v3.5.0)^102^. LHX2 peaks were called over IgG control with MACS3 (v3.0.5)^103^ callpeak, with a q-value cut off of 0.1 and then narrowPeak files were filtered for high confidence peaks (q-value ≤ 0.0001). Consensus peaks were then defined as loci that were present in 2 out of 3 replicates using dba.peakset from DiffBind (v3.16.0)^104^ and then processed the same as ganglionic eminence samples described above, with blacklisted regions removed and peaks filtered for distal loci.

### LHX2 ChIP-exonuclease (ChIP-exo)

ChIP-exo was performed by the Cornell University BRC Epigenomics Facility (RRID:SCR_021287) as previously described^71^. Dissected cortices from 27 CD-1 wild-type E13.5 mouse embryos were pooled into two tubes, flash-frozen in liquid nitrogen, and powderized using the SPEX 6875D cryogenic grinder. Ground tissue was crosslinked with 1% formaldehyde, quenched with a molar excess of Tris, and used for chromatin preparation. Benzonase-fragmented chromatin was incubated overnight with Protein A/Protein G (1:1) magnetic sepharose beads (Cytiva Life Sciences) pre-incubated with rabbit anti-LHX2 (Abcam ab184337, 5ug/ChIP) or rabbit IgG (Cell Signaling Technology #2729, 5ug/ChIP). ChIP-exo libraries were prepared from immunoprecipitated DNA, pooled at equimolar concentration, and size-selected by agarose gel excision (200-500bp; Qiagen). Sequencing was performed on the Element Biosciences AVITI24 to approximately 10 million 80bp paired-end reads per sample, with data management, quality control, and processing through the PEGR automated workflow (RRID:SCR_021861)^105^. Reads were aligned to the mm10 genome using bwa-mem, and Picard and samtools were used to filter out PCR duplicates and nonuniquely mapped reads. Crosslinking events and enriched motifs were then identified using ChExMix (v0.51)^106^ for LHX2 against IgG control. Events were filtered for high-confidence loci (score ≥ 100 ≈ q-value 0.0019). The genomic coordinates of ChExMix-called motifs were then identified within a 30 bp window upstream and downstream of the event locus using FIMO from the MEME suite (v5.5.9, p-value ≤ 0.001)^73^.

### Transcription factor motifs and alignment within MamRep434

The consensus sequence for MamRep434 was downloaded from Dfam^44^. Enrichment of human transcription factor motifs from HOCOMOCO v14^72^ was then identified using MEME suite’s FIMO^73^ (q-value ≤ 0.01). Multiple sequence alignment of MamRep434’s Dfam consensus and MamRep434 loci within human homeobox transcription factor footprints was performed using Muscle (v5.3.linux64)^107^ and visualized in JalView (v2.11.5.3).

### Transient transgenic enhancer reporter mice

Human MamRep434 sequences were amplified from purified genomic DNA using Phusion High-Fidelity DNA polymerase (NEB #M0530S) and then integrated into pENTR vectors through TOPO cloning (ThermoFisher #K252520). Sequences were then moved into the Hsp68-LacZ-Gateway plasmid (Addgene #37843) using LR recombination (Thermo #11791020) and validated by Plasmidsaurus. Plasmids were purified using an Endo-Free Maxiprep Kit (Qiagen #12362) and linearized through XhoI digest. Constructs were then injected into fertilized mouse oocytes and transplanted through in-vitro fertilization by the Cornell Stem Cell and Transgenic Core Facility. The resulting embryos were then harvested at embryonic day 13.5 and stained for beta-galactosidase expression.

### Immunohistochemistry

Heads from embryonic day 13.5 embryos were incubated in 4% PFA overnight at 4°C and then transferred to 30% sucrose overnight at 4°C. Samples were then flash frozen in Tissue-Tek O.C.T. Compound on dry ice and cryosectioned into 14 micron sections and dry mounted onto Superfrost Plus Microscope slides. Slides were then post-fixed in 4% PFA for 5 minutes and washed thrice in PBS with 0.1% Triton X-100. Slides were then blocked for one hour in PBS with 0.1% Triton X-100 and 4% normal donkey serum (Sigma #D9663) and incubated with primary antibodies (1:500 rabbit anti-LHX2, Abcam ab184337; 1:1000 chicken anti-beta-galactosidase, Abcam ab9361) in blocking solution overnight at 4°C. The following day, slides were then washed thrice with PBS with 0.1% Triton X-100 and then incubated for 1 hour in secondary antibodies (1:1,000 donkey anti-chicken IgY Alexa Fluor 555, Invitrogen #A78949; 1:1,000 goat anti-rabbit IgG Alexa Fluor 488, Invitrogen #A11008) in blocking solution. Slides were then washed thrice with PBS with 0.1% Triton X-100 and then mounted with Everbrite Mounting Medium with DAPI (Biotium #23002). Slides were imaged at 20X on a Leica Stellaris 3 confocal microscope using the Leica Application Suite X software.

## ACKNOWLEDGEMENTS

The authors thank Cedric Feschotte for his input on analyses and interpretation of results, Jason Chobirko for his permutation shuffling algorithm and input on analyses, and members of Feschotte laboratory at Cornell University for discussions during the development of this work. Full-service ChIP-exo experiments and sequencing of CUT&RUN libraries were performed by the Cornell University BRC Epigenomics Facility (RRID:SCR_021287). Data management, quality control, and processing employed the PEGR automated workflow (RRID:SCR_021861). Generation of enhancer transgenic mouse embryos was performed by Christian Abratte at the Cornell Stem Cell and Transgenic Core Facility. This work was supported by SFARI868055 to E.M.-P and support from Rita Allen Foundation and the Klingenstein-Simons Fellowship.

## AUTHOR CONTRIBUTIONS

Conceptualization, K.M.B. and E.M.-P.; Methodology, K.M.B. and E.M.-P.; Investigation, K.M.B., S.G., and E.M.-P.; Formal analysis, K.M.B.; Visualization, K.M.B.; Writing – original draft, K.M.B. and E.M.-P.; Writing – review & editing, all authors; Funding acquisition, E.M.-P.; Supervision, E.M.-P.

