## Supplementary Figures for "Ancient transposable element insertions supplied homeobox transcription factor binding sites for telencephalon development"

### Supplementary Figure 1

**A**

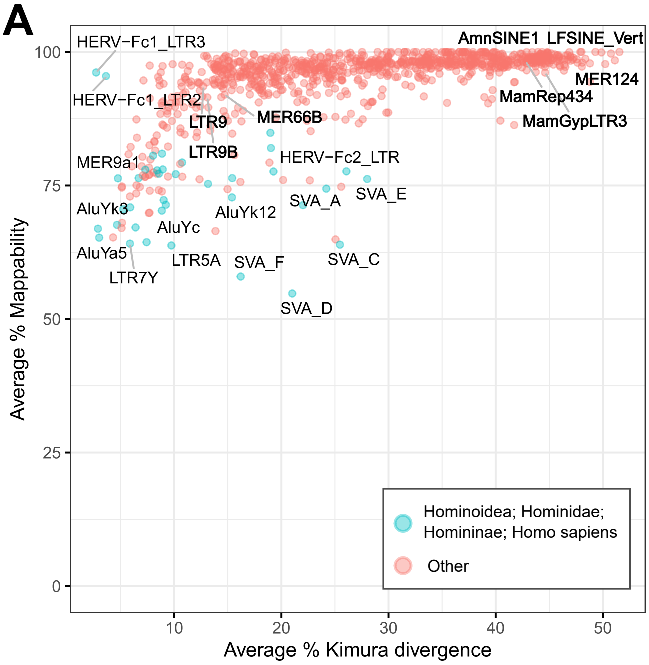


**B**

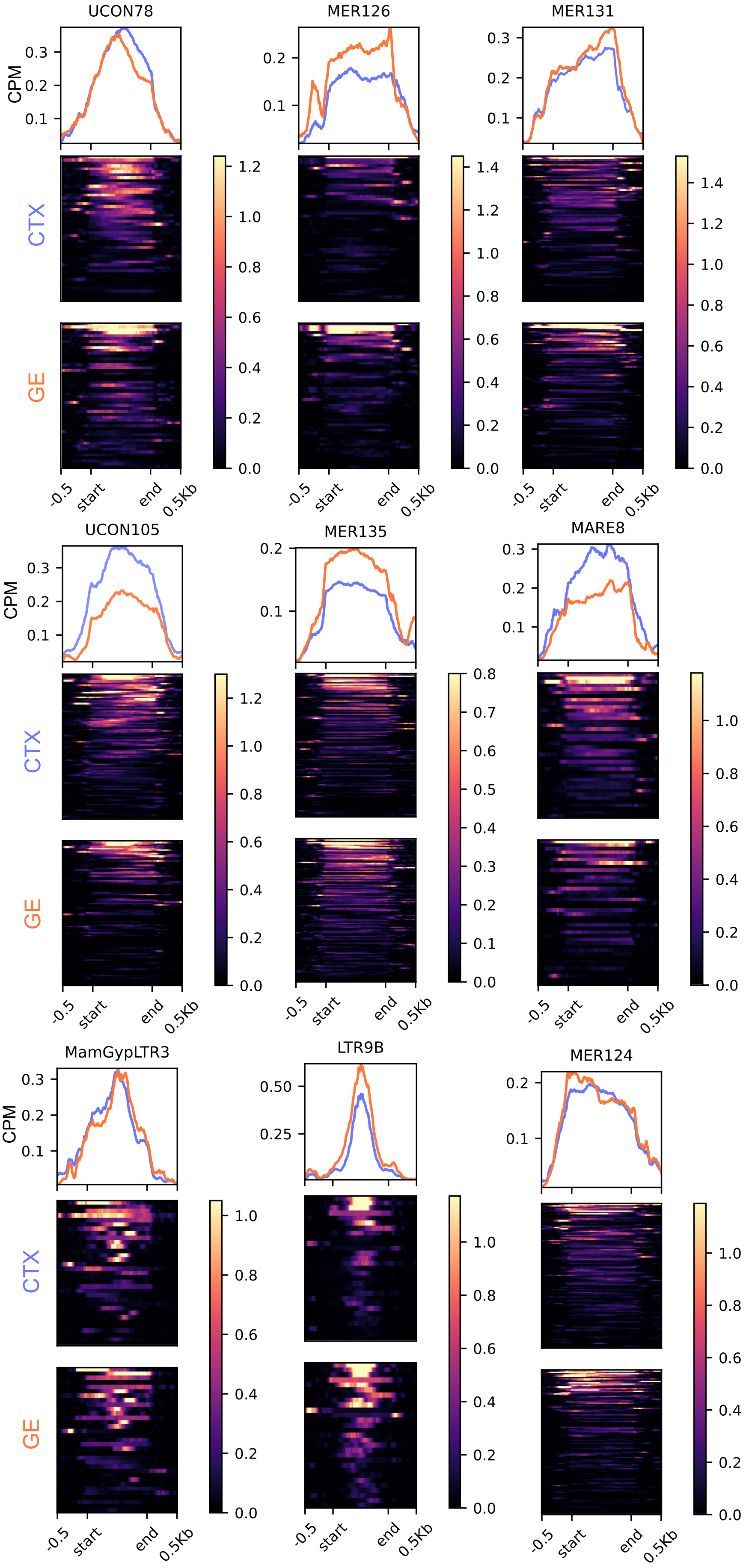


**C**

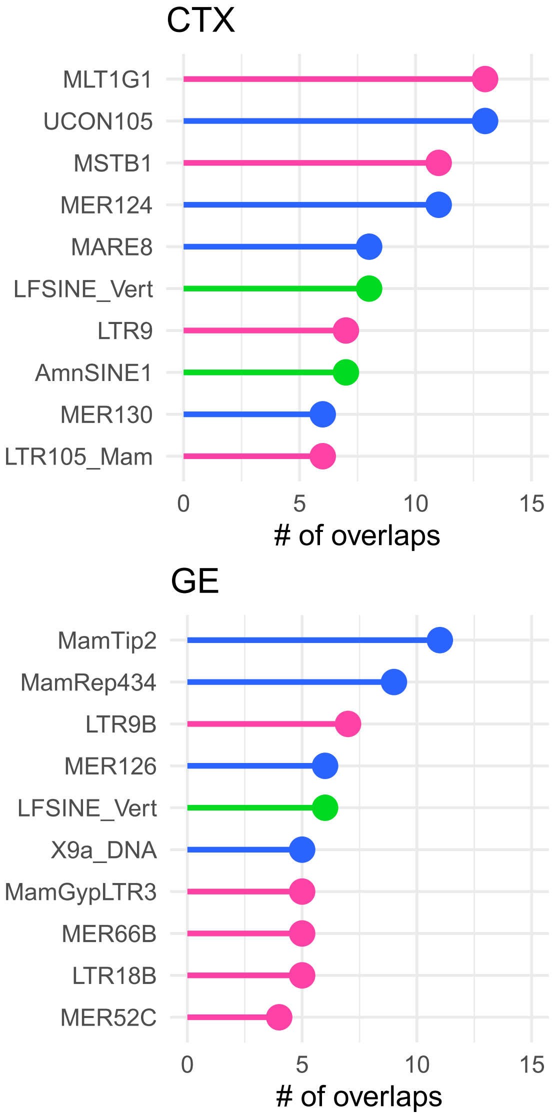

### Supplementary Figure 1

**A.** Average percent mappability of transposable element subfamilies annotated by RepeatMasker hg38. Percent mappability is based on 50 base pair kmer Umap score from UCSC genome browser. Average percent Kimura divergence is a proxy for age of the insertions, with younger TEs having lower divergence from their consensus sequence. TEs that emerged in more recent clades of human evolutionary history (Homo sapiens, Hominoidea, Homininae, Hominidae) are highlighted in blue. TEs that are enriched within human pREs highlighted in bold.

**B.** Average chromatin accessibility across enriched TE subfamilies within open chromatin regions (OCRs) (blue = cortex, CTX; orange = ganglionic eminences, GE). Start and end correspond to the beginning and end of the element. Solid lines represent average ATAC-seq signals of merged files, normalized to sequencing depth (counts per million mapped reads, CPM).

**C.** Top 10 TE subfamilies enriched within predicted cis-regulatory elements (pREs) specific to the cortex (CTX) or ganglionic eminences (GE) (permutation p-value $\leq 0.05$, 1,000 shuffles). Color represents the class of the element (blue = DNA, purple = LINE, pink = LTR, green = SINE).

### Supplementary Figure 2

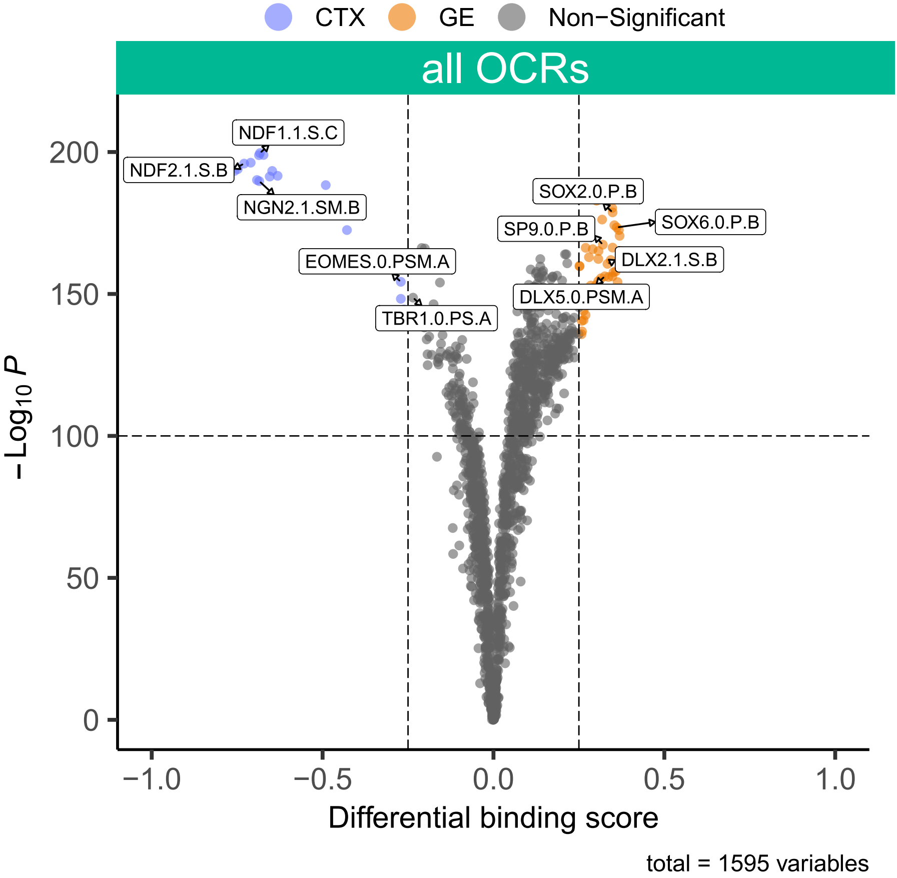

**Supplementary Figure 2 -** Volcano plot of the average differential binding score between the cortex (CTX, blue) and ganglionic eminences (GE, orange) for TOBIAS-called footprints within all distal open chromatin regions (OCRs). Negative values represent increased occupancy of the motif within the CTX and positive values indicate increased occupancy within the GE. Motif sequences from HOCOMOCO (v14).

### Supplementary Figure 3

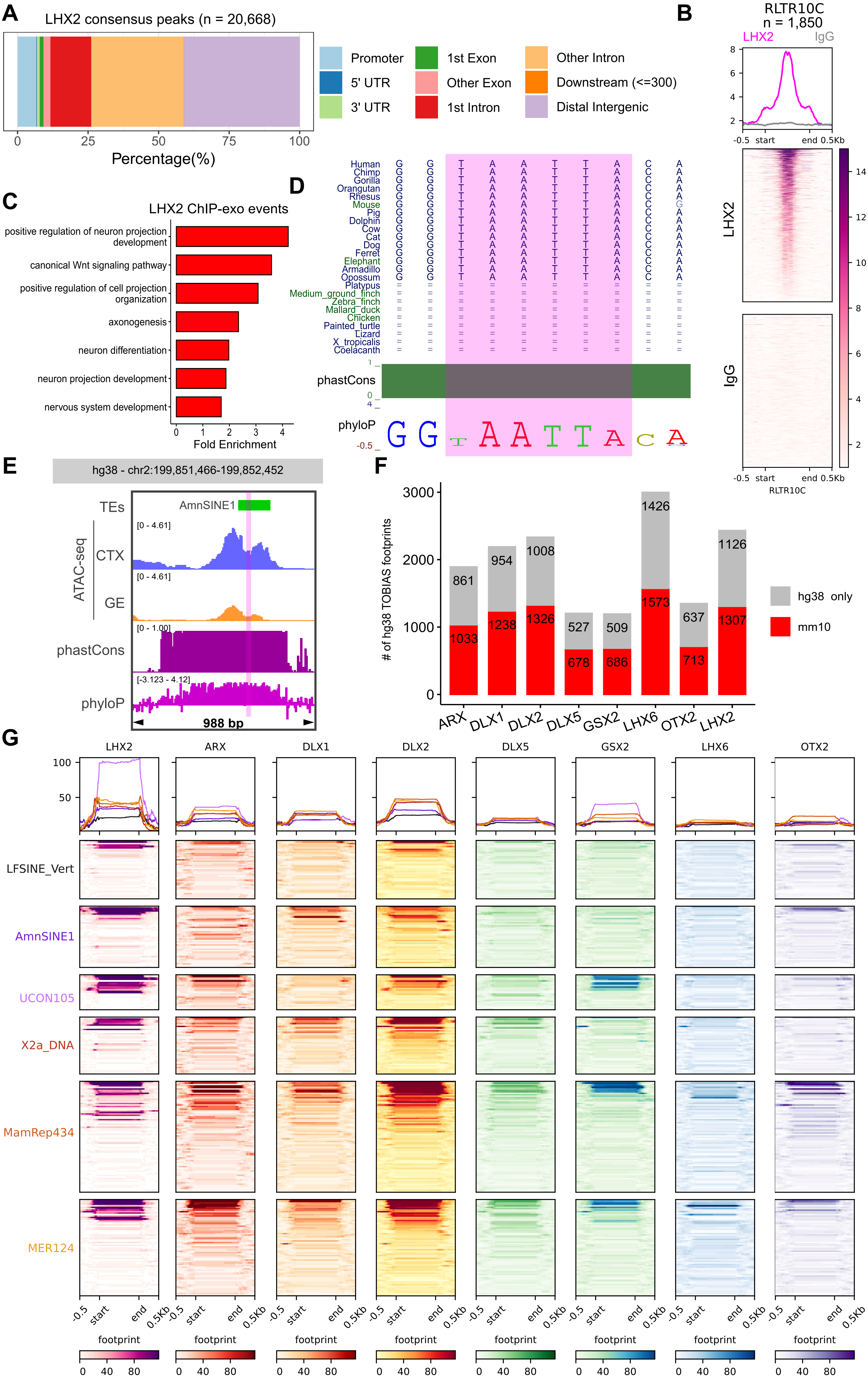

#### Supplementary Figure 3

**A.** ChIPSeeker annotation of consensus LHX2 CUT&RUN peaks within the developing mouse cortex (presence in 2 out of 3 replicates). Promoter regions were defined as within 500 base pairs +/- a given transcription start site.

**B.** Representative replicates of LHX2 and IgG CUT&RUN signal across annotated RLTR10C loci (n = 1,850) in the mm10 genome.

**C.** GREAT associated gene ontologies enriched at LHX2 ChIP-exo events in the mouse cortex (binomial adjusted p-value $\leq 0.05$ and hypergeometric adjusted p-value $\leq 0.05$).

**D.** Representative organisms from the UCSC 100 vertebrate genome alignment at an AmnSINE1 insertion located upstream of *SATB Homeobox 2* (*SATB2).* The core 5’-TAATTA-3’ homeobox recognition motif is highlighted in pink. phastCons and phyloP scores from the UCSC 100-way vertebrate alignment.

**E.** Accessibility in the human cortex (CTX, blue) and ganglionic eminences (GE, orange) at the same AmnSINE1 insertion upstream of *SATB2*. phastCons and phyloP scores from the UCSC 100-way vertebrate alignment. The region highlighted in pink corresponds to the TAATTA motif highlighted in D.

**F.** Human TOBIAS transcription factor footprints located within transposable elements that had an orthologous locus in the mm10 mouse genome (red) or were only present in the human hg38 genome (gray), based on LiftOver from the UCSC genome browser. Before LiftOver, motifs for a given transcription factor were merged into one consensus bed file, with motifs overlapping greater than 4 base pairs combined into one locus.

**G.** Binding of homeobox transcription factors in the developing mouse telencephalon at orthologous loci called as footprinted by homeobox transcription factors in the human telencephalon. Start and end correspond to the beginning and end of the TOBIAS-called footprint, with each row corresponding to a unique footprint locus.
